# Retention of pressure-induced chromatin accessibility does not exceed a matched-background null

**DOI:** 10.64898/2026.12.11.773152

**Authors:** Chi Zhang, Ping Zhang

**Affiliations:** Department of Cardiology, Beijing Tsinghua Changgung Hospital, School of Clinical Medicine, Tsinghua Medicine, Tsinghua University, No. 168 Litang Road, Changping District, Beijing 102218, China

**Author notes:** **Corresponding author:** Ping Zhang, PhD, Department of Cardiology, Beijing Tsinghua Changgung Hospital, School of Clinical Medicine, Tsinghua Medicine, Tsinghua University, No. 168 Litang Road, Changping District, Beijing 102218, China.

**Keywords:** chromatin accessibility, matched null model, BET inhibition, cardiac fibrosis, single-cell ATAC-seq, measurement reliability

## Abstract

**Background:** Epigenetic therapeutic strategies for organ fibrosis often assume that pathogenic chromatin states are retained—or “remembered”—after the inducing stimulus is removed. However, much of the supporting evidence compares stimulus-induced open chromatin regions directly against non-induced background regions. This contrast lacks a matched-background null model and fails to account for the measurement unreliability of ratio-type estimators under low sequencing coverage.

**Methods:** We re-analysed paired single-cell ATAC-seq (scATAC-seq) and RNA-seq (scRNA-seq) profiles generated from the same non-cardiomyocyte suspension across four experimental conditions (Sham, transverse aortic constriction [TAC], TAC+JQ1, and TAC with JQ1 withdrawn; n = 2 animals per condition) [1]. The reversal of TAC-induced chromatin opening was quantified using a per-peak ratio. We constructed a null model by matching non-induced peaks 3:1 to induced peaks based on GC content, peak width, and distance to the nearest transcription start site (TSS), followed by 1,000 within-stratum label permutations. A per-peak median and an aggregate ratio were evaluated in parallel as dual estimators. Furthermore, we estimated the signal-to-noise structure of the TAC-induced accessibility shift across biological replicates to determine whether individual per-peak estimates are statistically interpretable. Identical matching parameters, software implementations, and random seeds were applied to both endothelial cells and fibroblasts.

**Results:** Among stable peaks, the between-replicate variance of the TAC-induced shift (0.196) exceeded its across-peak variance (0.034), yielding a negative reliability ratio (λ < 0). Because individual per-peak reversal estimates were dominated by noise and thus uninterpretable, analyses were restricted to set-level statistics. In both endothelial cells and fibroblasts, retention of TAC-induced open peaks did not exceed the matched-background null in either the JQ1-treated or JQ1-withdrawn arms (effect sizes: -0.06 to -0.20; two-sided p = 0.001–0.10), with the per-peak median and aggregate estimators showing concordant direction and magnitude. At the set level, aggregate retention was 0.54–0.55 for induced peaks compared with 0.90–0.94 for weakly moved peaks passing the evaluability filter (note that the latter is elevated by denominator filtering and applies solely to the filtered subset). On an absolute scale, the median JQ1-induced accessibility change was 0.63 log-counts per million (log-CPM) for induced peaks versus 0.20 for stable peaks; within stable peaks, TAC-arm and JQ1-arm shifts co-varied (ρ = 0.47). Following nearest-neighbour matching on the denominator, reversal in the withdrawal arm was approximately 0.10 units shallower in fibroblasts than in endothelial cells. However, because the ratio estimator exhibited distinct denominator-dependence across cell types (depth slopes of +0.174 vs. +0.024), the biological interpretability of this residual cross-cell-type difference remains limited.

**Conclusions:** Pressure-induced chromatin accessibility did not exhibit retention above a matched-background null model, indicating that persistence after drug withdrawal cannot be assumed as a general property of pressure-overloaded chromatin states. Reversal depth is governed primarily by initial induction strength rather than cell-type identity. Establishing a matched-background null model is a necessary prerequisite for substantiating claims of chromatin memory.

## 1. Introduction

Organ fibrosis is reversible to a clinically meaningful extent. In preclinical models of cardiac pressure overload, relieving mechanical stress allows partial regression of the fibrotic program; nevertheless, relapse is frequent, and the antifibrotic effects of bromodomain and extra-terminal (BET) inhibitors often rebound once dosing ceases [2–4]. These clinical and experimental observations have fostered a widespread working hypothesis: that diseased cells retain an “epigenetic memory” at the chromatin level, necessitating continuous pharmacological suppression.

However, the evidentiary basis for chromatin-level memory contains a structural methodological vulnerability that has not been systematically addressed. Studies reporting persistent chromatin accessibility after stimulus removal have almost universally relied on a single comparison structure: contrasting stimulus-induced open regions against non-induced background regions [5–8]. Yet, these two peak populations differ systematically in GC content, peak width, sequencing coverage, and proximity to transcription start sites (TSS)—the exact genomic covariates that govern ATAC-seq signal plasticity, library sensitivity, and the variance of ratio-type estimators. Consequently, the observation that induced peaks exhibit greater apparent retention is confounded by baseline structural differences between induced and background loci.

Two properties of ratio estimators exacerbate this confounding. First, when the denominator (the stimulus-induced shift itself) is small, measurement noise dominates the ratio. Second, the direction of the resulting bias is systematic: because the numerator and denominator share the baseline term, random fluctuations that shrink the denominator artificially inflate the retention ratio. Without a matched-background control, the chromatin memory hypothesis cannot be rigorously evaluated; the issue is not that prior conclusions are necessarily incorrect, but that the underlying premise has remained formally untested.

To test this hypothesis directly, we re-analysed paired single-cell ATAC-seq (scATAC-seq) and single-cell RNA-seq (scRNA-seq) datasets generated from the same non-cardiomyocyte suspension across four experimental conditions: Sham, transverse aortic constriction (TAC), TAC treated with the BET inhibitor JQ1 (TAC+JQ1), and TAC following JQ1 withdrawal (two animals per condition) [1, 9]. Two parenchymal populations—endothelial cells and fibroblasts—were analysed in parallel. Within this experimental design, the TAC+JQ1 arm probes BRD4-dependent chromatin plasticity [10, 11], the withdrawal arm assesses spontaneous relaxation after pharmacological pressure is released under sustained mechanical load, and the Sham group provides the baseline. We constructed a matched null model by pairing each induced peak 3:1 with non-induced control peaks matched on GC content, peak width, and TSS distance via stratified greedy matching, followed by within-stratum label permutation. Two set-level estimators were pre-planned—a per-peak median and an aggregate ratio —under the pre-planned rule that the aggregate estimator would take precedence in the event of discordance. Figure 1 summarizes the study design and pre-planned analytical pipeline.

**Fig 1.**
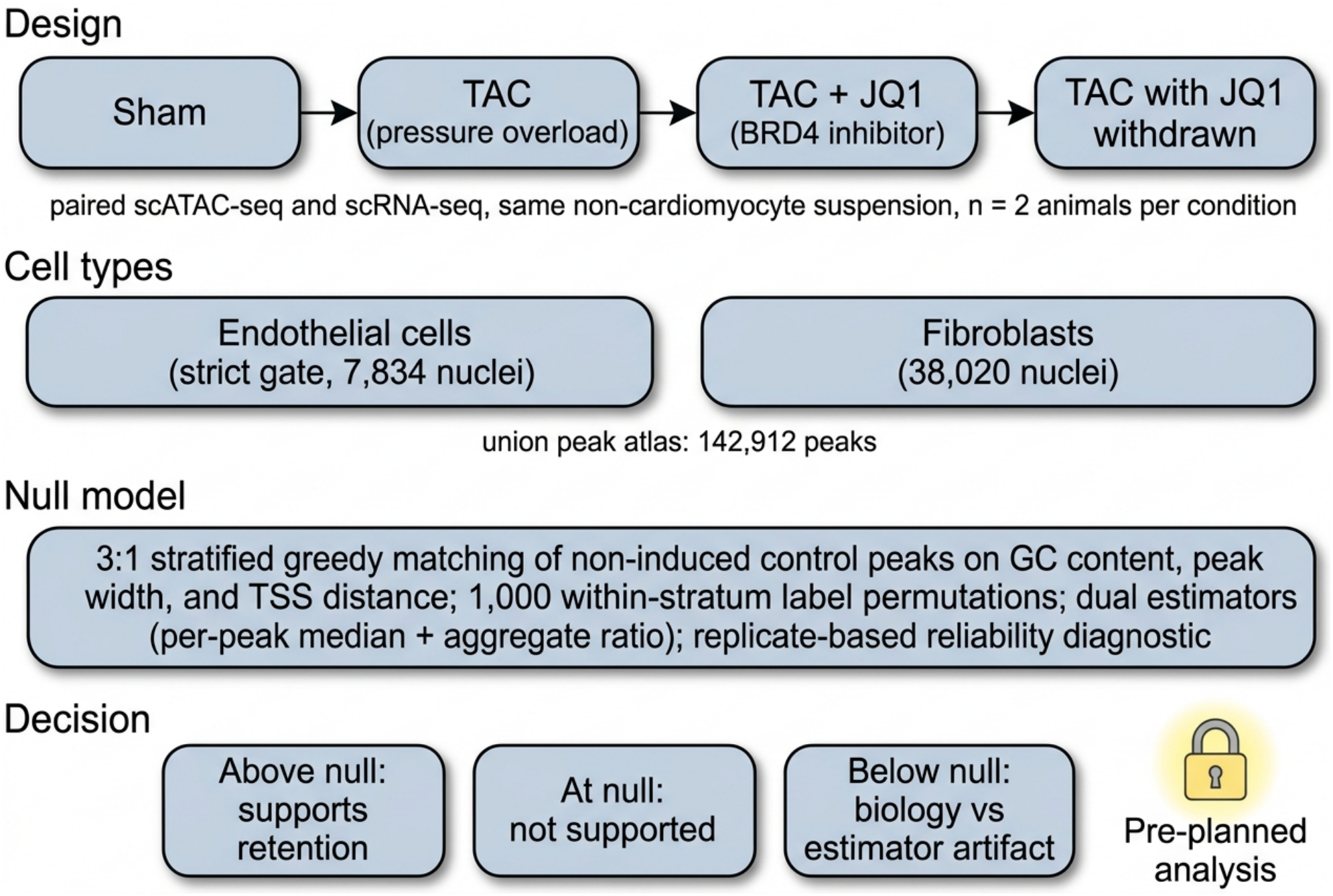
Design and pre-planned analysis chain. Four-condition paired design (n = 2 animals per condition), same-suspension scATAC-seq/scRNA-seq, cell-type split, 3:1 stratified greedy matching (GC content, peak width, TSS distance), 1,000x within-stratum label permutation, dual estimators with a pre-planned discordance rule, replicate-based reliability diagnostic, and the pre-planned three-branch decision tree. The figure contains no experimental results; the only highlighted element is the pre-planning lock.

We pre-planned three possible outcomes regarding whether the retention of induced peaks exceeds the matched background: (i) observed retention is significantly above the null, supporting chromatin memory; (ii) observed retention is indistinguishable from the null, providing no support for memory; or (iii) observed retention is significantly below the null, requiring separation of biological hyper-reversibility from estimator artifacts. Decision rules for interpreting each branch were locked prior to evaluating the retention metrics. Beyond resolving which outcome applies to pressure-overloaded cardiac parenchymal cells, this work establishes a generalizable methodological framework— combining a covariate-matched null model with a replicate-based reliability diagnostic—for evaluating chromatin retention claims.

## 2. Results

### 2.1 Atlas construction, candidate peak sets, and the structure of evaluability

From the eight scATAC-seq libraries (four conditions × two biological replicates), we reconstructed a union atlas of 142,912 accessibility peaks. Two parenchymal populations were extracted for parallel analysis: fibroblasts (38,020 nuclei) and a stringently gated endothelial population (7,834 nuclei; 7.6% of total). Although this endothelial fraction falls below the typical range for non-cardiomyocyte suspensions (15–45%) due to our strict quantile-plus-dominance double gating, three independent lines of evidence confirm that the source libraries were not depleted of endothelial cells: cluster-level enrichment comprising ∼32,000 nuclei, a 66-fold fragment-level marker specificity, and the per-condition cell counts reported in the original study [1]. A broader endothelial gate (26,312 nuclei) was reserved exclusively for a pre-planned sensitivity analysis. Following replicate merging, per-condition endothelial counts under the strict gate were 1,359 (Sham), 1,163 (TAC), 3,007 (TAC+JQ1), and 2,305 (JQ1 withdrawn). Two individual libraries containing fewer than 500 endothelial nuclei were merged at the condition level; all group-level comparisons are treated as descriptive (n = 2 animals per condition).

Candidate induced peaks were defined identically within each cell type by testing for differential accessibility between TAC and Sham on per-sample pseudobulk profiles (edgeR quasi-likelihood F-test, n = 2 per group, descriptive; false discovery rate [FDR] < 0.05 and log_2FC > 0), without imposing any retention-related selection criteria [12]. This yielded 607 endothelial and 9,155 fibroblast TAC-opened candidate peaks. In addition, a previously defined fibroblast activation-associated peak set (APRE; 707 peaks) was included for exploratory evaluation.

A central structural feature of our matched-background test is the evaluability attrition waterfall (Fig. 2A). For a candidate stratum to be evaluable, both the candidate peak and at least two of its matched control peaks must pass a minimum denominator filter (|Δ_TAC| ≥ 0.1 on the log-CPM scale) to prevent division-by-zero instability. Because control peaks are defined by their stability between Sham and TAC, the majority fail this denominator threshold. Consequently, 207 of 607 endothelial strata and 1,769 of 9,155 fibroblast strata (plus 156 of 707 APRE strata) were retained as evaluable. Excluded endothelial candidate peaks were systematically narrower than evaluable candidates (median width 737 bp vs. 868 bp, p = 8 × 10^-5), whereas GC content and TSS distance did not differ significantly (Fig. 2B). Because the evaluable subset is mildly enriched for wider peaks, its set-level retention statistics sit approximately 0.03–0.05 units above the full candidate distribution (full vs. subset comparisons are detailed in the Supplement). Accordingly, our null-model conclusions apply strictly to the matchable strata, representing an absence of effect within the testable domain rather than a failure of the statistical test. Notably, the denominator distributions (Δ_TAC) differed substantially between endothelial cells and fibroblasts (Fig. 2C), a feature that directly informs the cross-cell-type comparisons in Section 2.4.

**Fig 2.**
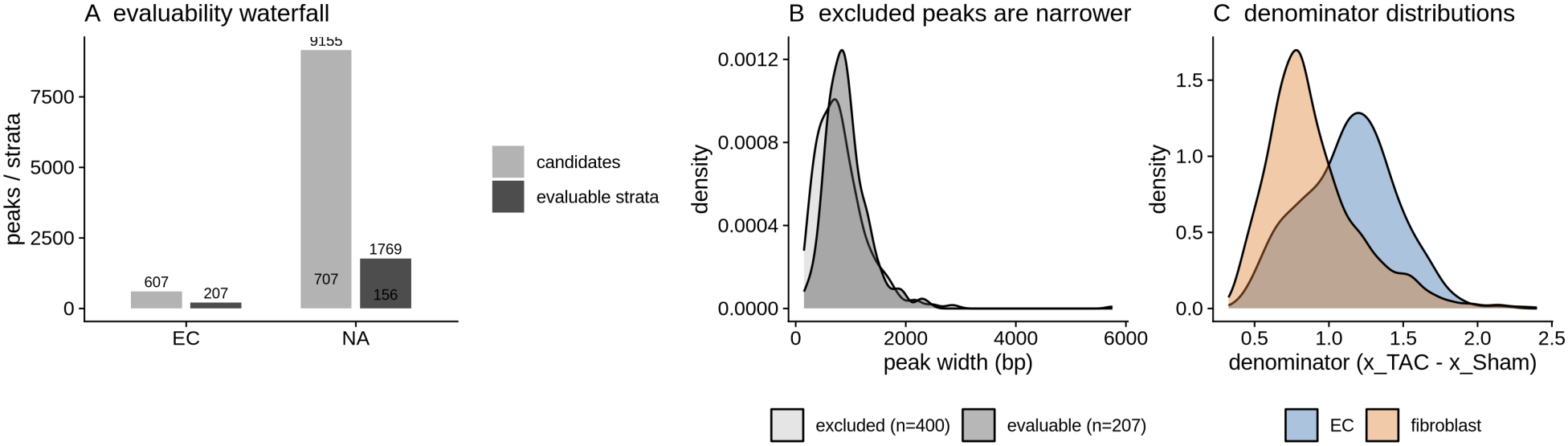
Evaluability structure. (A) Waterfall from candidate peaks to evaluable matched strata (EC 607 to 207; fibroblast opened 9,155 to 1,769; APRE 707 to 156). (B) Excluded endothelial candidates are narrower (median 737 vs 868 bp, p = 8e-5). (C) Denominator distributions by cell type.

### 2.2 TAC-induced chromatin opening does not exceed the matched-background null in either cell type

The primary results of the symmetric matched-background permutation tests are presented in Table 1 and Figure 3. Both cell types were evaluated using identical control selection criteria (non-induced peaks with |log_2FC| < 0.25 and FDR > 0.5), identical 3:1 stratified greedy matching on GC content, peak width, and TSS distance, and identical within-stratum permutation procedures (1,000 iterations with a fixed random seed).

**Fig 3.**
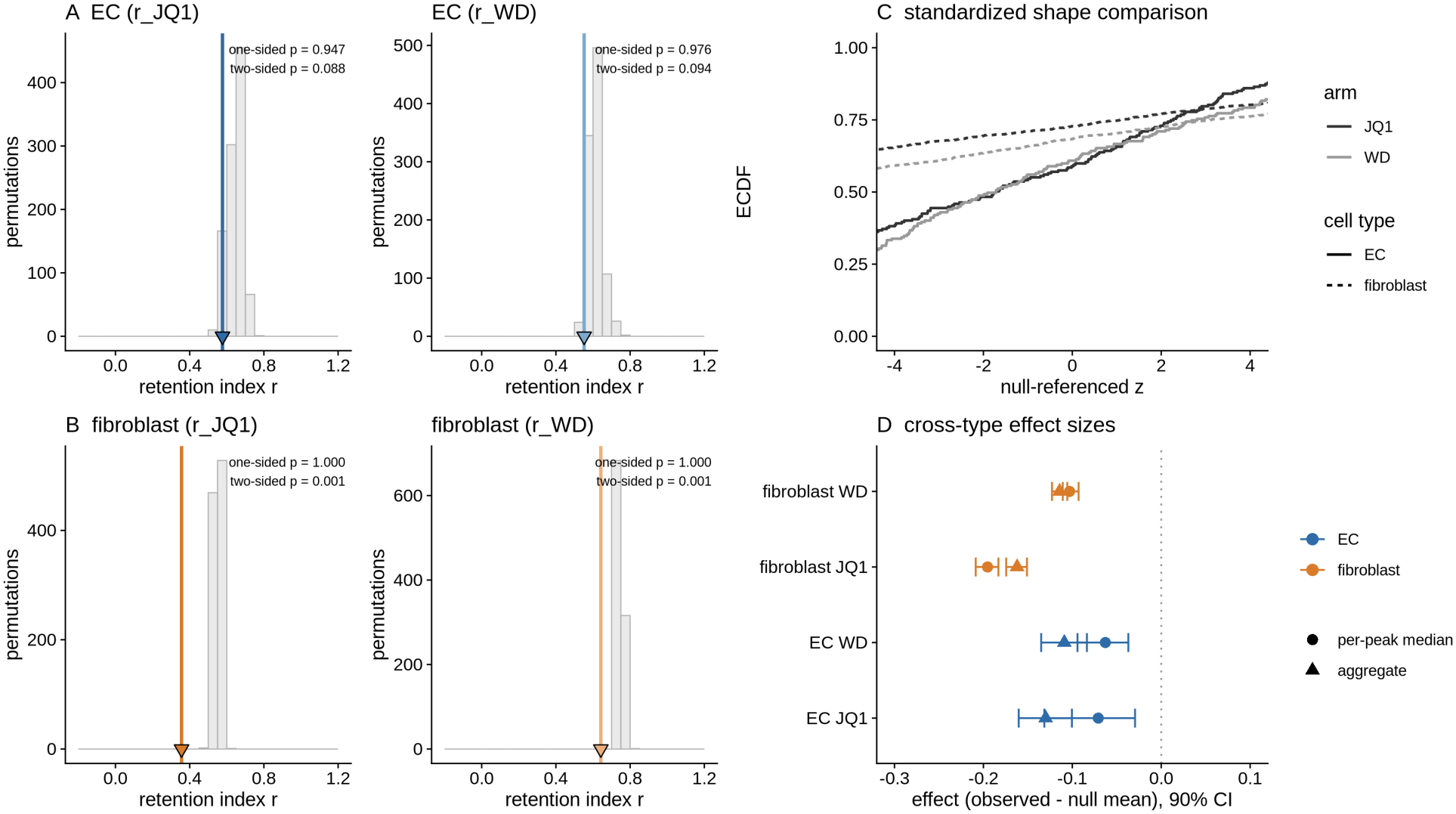
Matched-background null test. (A, B) Permutation null histograms with observed statistic marked; one- and two-sided empirical p values in panel corners. Panels A and B share an identical r-axis range and histogram binning (bin width 0.05); their vertical axes are not comparable because the number of matched strata differs (207 vs 1,769). Cross-cell-type comparison is confined to Panel C (shape, standardized) and Panel D (effect size, original units, 90% CI from permutation/ bootstrap quantiles).

**Table 1. Matched-background permutation tests across cell types and estimators.** Reported values include the observed set-level retention statistic, the permutation null mean, one-sided (p_1, testing observed > null) and two-sided (p_2) empirical p-values, the net effect size (Observed - Null mean), and the number of evaluable strata (n).

Set | Arm | Estimator | Observed | Null mean | p_1 | p_2 | Effect | n strata |

:— | :— | :— | :—: | :—: | :—: | :—: | :—: | :—: |

Fibroblast opened | r_JQ1 | Per-peak median | 0.356 | 0.552 | 1.000 | 0.001 | -0.195 | 1,769 | Fibroblast opened | r_WD | Per-peak median | 0.642 | 0.745 | 1.000 | 0.001 | -0.103 | 1,769 | Fibroblast opened | r_JQ1 | Aggregate | 0.363 | 0.525 | 1.000 | 0.001 | -0.162 | 1,769 |

Fibroblast opened | r_WD | Aggregate | 0.641 | 0.755 | 1.000 | 0.001 | -0.114 | 1,769 |

Endothelial | r_JQ1 | Per-peak median | 0.577 | 0.648 | 0.947 | 0.088 | -0.071 | 207 |

Endothelial | r_WD | Per-peak median | 0.552 | 0.615 | 0.976 | 0.094 | -0.063 | 207 |

Endothelial | r_JQ1 | Aggregate | 0.556 | 0.686 | 1.000 | 0.002 | -0.130 | 207 |

Endothelial | r_WD | Aggregate | 0.566 | 0.675 | 1.000 | 0.002 | -0.109 | 207 |

In neither cell type, under neither treatment arm, and with neither estimator did the observed retention statistic exceed the matched-background null. In accordance with our pre-planned decision rules, retention above background was not detected; in fact, point estimates consistently fell below the null expectation. Consequently, the apparent retention in endothelial cells (r approx 0.55), which might otherwise be interpreted as partial chromatin memory, does not represent a property specific to TAC-induced peaks. Whether the below-null deviation reflects genuine biological hyper-reversibility or estimator behavior at small denominators is addressed in Section 2.4.

Figure 3 illustrates these distributions in detail. Panels A and B display the permutation null distributions alongside the observed statistics for endothelial cells and fibroblasts on a uniform axis, reporting both one-sided and two-sided empirical p-values. Overlaying the four null-referenced, standardized empirical distribution functions (two cell types × two arms; Fig. 3C) revealed highly congruent distribution shapes, indicating that differences across conditions are confined to location shifts rather than distributional shape. All eight net effect sizes (two sets × two arms × two estimators) and their permutation/bootstrap quantile intervals fell below zero (Fig. 3D). Although fibroblast retention statistics sat further below their respective nulls than endothelial statistics, the null means themselves differed substantially between cell types (0.552 and 0.745 in fibroblasts vs. 0.648 and 0.615 in endothelial cells for r_JQ1 and r_WD, respectively). Consequently, an unadjusted cross-cell-type difference of 0.217 in median r_WD shrinks to 0.02–0.04 once each population is referenced to its own matched background, demonstrating that apparent differences in raw retention indices largely reflect differences in background behaviour.

Because a non-significant superiority test supports only the absence of detection rather than true equivalence, we performed pre-planned two one-sided equivalence tests (TOST; equivalence bounds δ = ± 0.1, 90% confidence intervals derived from 1,000 bootstrap resamples across strata) [13]. Formal equivalence within ± 0.1 of the null mean was established for one of the eight contrasts (endothelial withdrawal arm, per-peak median: 90% CI -0.094 to -0.037). The remaining contrasts were either significantly below the null (fibroblasts, both arms) or statistically inconclusive. We therefore summarize the overall finding as “not detected above background.”

An exploratory re-evaluation of the fibroblast APRE peak set (156 evaluable strata) in the JQ1 and withdrawal arms yielded consistent results: observed per-peak medians were 0.571 and 0.756 versus null means of 0.654 and 0.840 (two-sided p = 0.102 and 0.079; aggregate estimator two-sided p = 0.007 and 0.004), confirming that even peaks pre-selected by retention-adjacent criteria do not exceed a matched background.

### 2.3 Reversal depth is governed by induction strength

One robust pattern emerged from the matched-null analysis, running counter to the chromatin memory hypothesis: chromatin reversal depth scales with initial induction strength. At the set level, the aggregate retention ratio for TAC-induced endothelial peaks was 0.543 in the JQ1 arm and 0.552 in the withdrawal arm, compared with 0.902 and 0.941 for weakly moved control peaks passing the evaluability filter (Fig. 4A). In interpreting this contrast, three methodological boundaries must be noted: (i) these values represent set-level aggregates; (ii) the high retention values (0.90–0.94) apply strictly to the subset of weakly moved peaks surviving the |Δ_TAC| ≥ 0.1 denominator filter rather than all stable peaks genome-wide; and (iii) differences in measurement precision between strongly induced and weakly moved peaks cannot be completely disentangled from biological differences.

**Fig 4.**
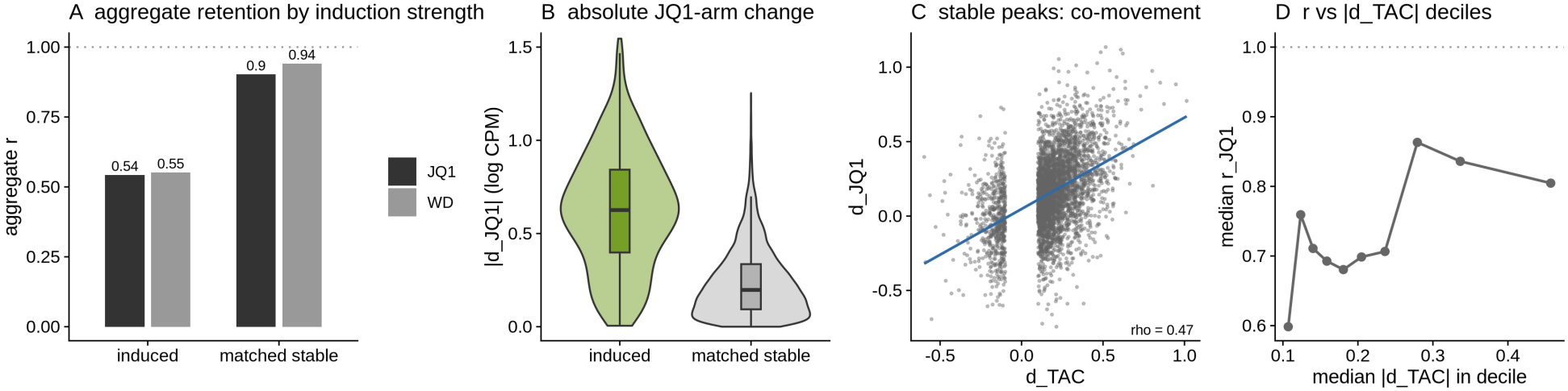
Reversal depth versus induction strength (endothelial set). (A) Aggregate retention of induced peaks (0.543/0.552) versus evaluable-filtered weakly-moved peaks (0.902/0.941). (B) Absolute JQ1-arm change (median 0.626 vs 0.197). (C) Stable-peak co-movement of TAC- and JQ1-arm shifts (rho = 0.47). (D) r versus |d_TAC| deciles within stable peaks, shown as shape only.

To verify that this gradient was not a mathematical artifact of dividing similar absolute changes by different denominators, we examined accessibility shifts on an absolute scale (Fig. 4B). The median absolute shift under JQ1 (|Δ_JQ1|) was 0.626 log-CPM for induced peaks versus 0.197 log-CPM for stable peaks, confirming a larger physical remodeling in induced regions. Furthermore, within the stable peak set, TAC-induced shifts and JQ1-arm shifts positively co-varied (ρ = 0.47; Fig. 4C)—peaks showing minor upward drift during TAC tended to maintain that drift under JQ1—ruling out pure denominator noise as the sole driver of the 0.90–0.94 aggregate ratio. In addition, plotting per-peak r across deciles of |Δ_TAC| within stable peaks did not reveal the monotonic decline predicted by a pure small-denominator artifact (Fig. 4D).

A parallel gradient was observed in fibroblasts, where aggregate retention for induced peaks (0.363 in JQ1; 0.641 in withdrawal) consistently sat below that of matched stable controls (0.525 and 0.755, respectively). Thus, across both parenchymal lineages, strongly induced regulatory elements revert more completely upon BRD4 inhibition than weakly perturbed elements, whereas low-amplitude chromatin fluctuations remain comparatively static.

### 2.4 Measurement structure: why per-peak estimates are uninterpretable

To evaluate whether retention ratios can be meaningfully interpreted at the level of individual genomic loci, we quantified the signal-to-noise structure of the denominator (Δ_TAC) across biological replicates. Among stable peaks, the between-replicate error variance of Δ_TAC was 0.196, substantially exceeding the across-peak variance of 0.034 (Fig. 5A). This yields a negative reliability ratio (λ = 1 - σ^2_noise / σ^2_observed < 0), demonstrating that individual per-peak Δ_TAC values are dominated by measurement noise. Under a negative reliability ratio, individual per-peak reversal ratios are statistically uninterpretable, providing an objective criterion for restricting reporting to set-level medians and aggregates.

**Fig 5.**
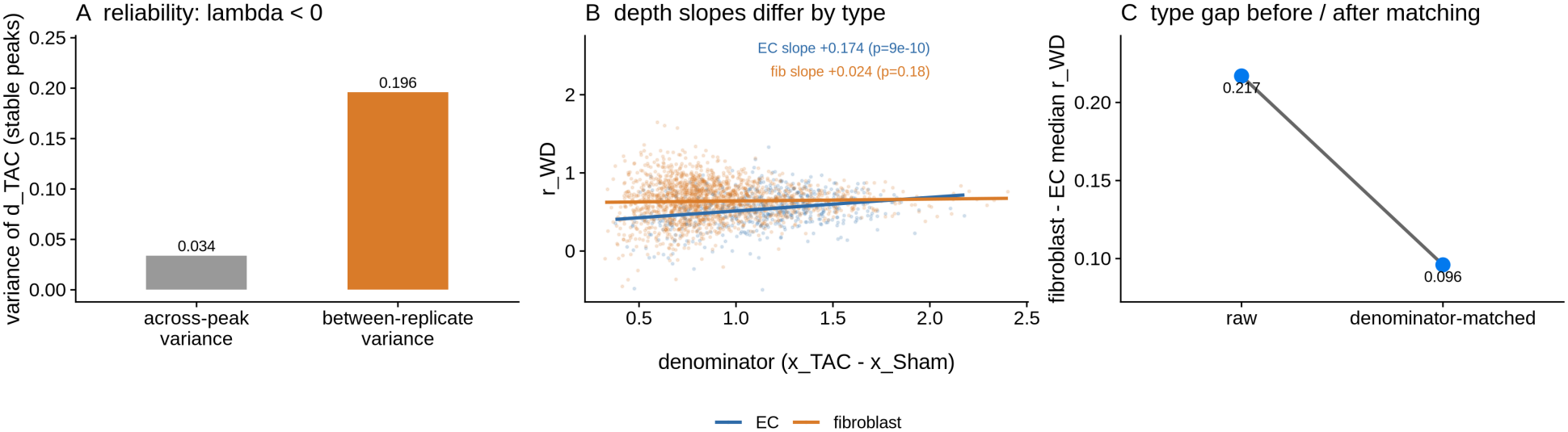
Measurement structure. (A) Between-replicate variance of d_TAC (0.196) exceeds across-peak variance (0.034): reliability ratio lambda < 0, per-peak estimates not interpretable. (B) Depth slopes differ by cell type (EC +0.174, p = 9e-10; fibroblast +0.024, p = 0.18). (C) Fibroblast-minus-EC median r_WD gap before (0.217) and after (0.096) nearest-neighbour denominator matching; interpretation limited by estimator heterogeneity between cell types.

Consistent with the absence of distinct, locus-specific memory states, the distributions of per-peak reversal ratios were strictly unimodal across both cell types and both treatment arms (Hartigan’s dip test, 1,000 permutations, p > 0.9 for all sets) [14]. There was no statistical evidence supporting discrete subclasses of “erased” versus “retained” peaks; rather, chromatin reversal distributes as a continuous spectrum.

Finally, we identified marked heterogeneity in estimator behavior between cell types. Within endothelial cells, per-peak r_WD correlated positively with the denominator Δ_TAC (linear slope = +0.174, p = 9 × 10^-10), whereas in fibroblasts the slope was nearly flat (+0.024, p = 0.18; Fig. 5B). Because the ratio estimator exhibits different denominator sensitivity in the two lineages, direct cross-cell-type comparisons of raw retention indices are confounded beyond simple differences in sequencing depth. While the unadjusted difference in median r_WD between fibroblasts and endothelial cells was 0.217, nearest-neighbour matching on the denominator reduced this gap to 0.096 (Fig. 5C; an ANCOVA sensitivity estimate yielded +0.116, though its homogeneity-of-slopes assumption is violated). Given the underlying estimator heterogeneity, this residual ∼0.10 difference cannot be definitively attributed to cell-type-specific biology.

## 3. Discussion

In this study, we tested whether pressure overload-induced chromatin accessibility in cardiac endothelial cells and fibroblasts persists after pharmacological BET inhibition and subsequent drug withdrawal above a covariate-matched background null. Across both cell types, both experimental arms, and two pre-planned estimators, TAC-induced peaks failed to exceed the matched null model; where significant deviations occurred, retention in induced peaks was lower than in matched background controls. Moreover, the extent of chromatin reversal scaled with initial induction strength rather than cell-type identity.

Why has the concept of persistent chromatin memory remained so prevalent in the literature? Our findings point to three methodological factors. First, conventional analyses suffer from a comparison-object mismatch: contrasting stimulus-induced peaks against unmatched non-induced regions confounds biological retention with baseline differences in GC content, peak width, and TSS proximity —variables that directly modulate ATAC-seq signal plasticity and measurement noise. Second, ratio-type estimators are subject to directional bias: when the denominator (Δ_TAC) is small, shared baseline fluctuations systematically inflate the retention ratio upward, biasing naive analyses toward confirming the memory hypothesis. Third, positive claims of epigenetic memory are favoured by publication bias. By introducing a matched-background calibration, we show that naive comparisons in this dataset carry an upward bias of 0.06 to 0.20 retention units. In any research field where the standard analytical contrast embeds a hypothesis-aligned bias of this magnitude, apparent evidence for retention will accumulate even in the absence of a true biological effect.

These findings carry several implications for epigenetic translational research in organ fibrosis. First, pan-BET inhibition lacks disease selectivity at the chromatin level: JQ1 shifted accessibility in the same direction across both TAC-induced peaks and matched stable background peaks, and induced loci did not retain accessibility above background. This provides a quantitative counterargument to the view that systemic epigenetic inhibitors selectively reset pathogenic chromatin states. Second, intermittent dosing or “drug holiday” regimens intended to mitigate BET inhibitor toxicity require careful justification, as chromatin rebound upon JQ1 withdrawal occurred broadly across both parenchymal cell types and across the majority of open regions. Third, as an exploratory hypothesis, initial induction strength may stratify pharmacological reversibility: strongly induced enhancers underwent more complete aggregate reversal (0.54) than filtered weakly moved elements (0.90), suggesting that hyper-responsive regulatory elements are disproportionately sensitive to BRD4 inhibition. Importantly, our results do not support the conventional mechanistic chain linking persistent fibrotic chromatin memory to post-withdrawal relapse and the consequent need for continuous BET inhibition.

Several limitations and boundary conditions of this study warrant explicit statement. Because the source dataset comprises two animals per condition, group-level comparisons are descriptive and lack statistical power for formal dose-response inference. Although denominator matching mitigates coverage disparities, residual differences in measurement precision between strongly induced and stable peaks cannot be entirely eliminated. As noted, estimator slope heterogeneity between endothelial cells and fibroblasts precludes a definitive biological interpretation of the residual ∼0.10 cross-cell-type difference in withdrawal retention. Furthermore, our negative conclusions apply specifically to the matchable strata surviving the denominator filter and should not be extrapolated to narrow, low-amplitude peaks genome-wide. At the transcriptional level, *Nrg1* expression followed the expected trajectory (induced by TAC, suppressed by JQ1, and partially recovering upon withdrawal), but no chromatin-level conclusions could be drawn for this locus because its ATAC-seq accessibility remained near background levels. Finally, because formal equivalence within ± 0.1 was confirmed in only one of eight contrasts, our findings demonstrate an absence of detectable retention above background rather than formal proof of exact equivalence.

Beyond the specific context of cardiac fibrosis, we propose a four-part methodological checklist for evaluating future claims of chromatin retention, memory, or genomic bookmarking: (i) implementation of a matched-background null model (matching on at least GC content, peak width, and TSS distance with within-stratum permutation); (ii) parallel reporting of dual estimators (per-peak median and set-level aggregate ratio) with a pre-planned hierarchy for discordance; (iii) a replicate-based reliability diagnostic (λ), where λ < 0 disqualifies individual per-peak reporting; and (iv) transparent documentation of the evaluability attrition introduced by denominator filtering. This framework can be readily applied to audit existing epigenomic datasets.

## 4. Methods

### Data source and experimental design

Publicly available paired scATAC-seq and scRNA-seq datasets were obtained from the Gene Expression Omnibus (GEO accession: GSE155882) [9]. In the original study [1], libraries were generated from the same non-cardiomyocyte suspension isolated from mouse hearts across four conditions: Sham, TAC, TAC+JQ1, and TAC with JQ1 withdrawn (n = 2 biological replicates per condition). Cardiomyocytes were depleted prior to sequencing during wet-lab processing and were excluded from this analysis. Notably, the withdrawal arm represents pharmacological release under sustained mechanical pressure overload (TAC maintained while JQ1 dosing ceased) rather than a stimulus-removal and re-challenge paradigm; accordingly, all metrics in this arm reflect accessibility following drug release rather than re-induction kinetics.

### Cell-type identification and gating

Fibroblasts (38,020 nuclei) were defined using established marker-based cluster annotations. Endothelial cells were isolated using a stringent double-gating strategy prior to any retention analysis: nuclei were required to exhibit a composite endothelial gene-activity score (*Pecam1, Kdr, Flt1, Cdh5, Emcn*, and *Apln*) above the 90th percentile and exceeding 3× the fibroblast marker score, with at least 1,000 accessible peaks detected per nucleus. This strict gate yielded 7,834 high-confidence endothelial nuclei, supported by a 66-fold fragment-level enrichment of endothelial markers over *Col1a1* and a 99.5% pass rate on the 3× dominance criterion. Because endothelial and fibroblast nuclei originated from the same cell suspension, potential doublet contamination was controlled via this bidirectional fragment-level marker contrast rather than an automated doublet-calling heuristic. A broader endothelial gate (26,312 nuclei) was evaluated post hoc solely for a pre-planned sensitivity check on the r_JQ1 distribution.

### Pseudobulk construction, normalization, and candidate peak definition

Fragment counts were summed across the 142,912 union peaks (restricted to canonical chromosomes) per biological sample within each cell type, defining library size as the total in-set fragment count. Counts were normalized to log1p(CPM × 10^6), and condition-level profiles were calculated as the mean of the two biological replicates. Differential accessibility between TAC and Sham was assessed on per-sample pseudobulk matrices using the edgeR quasi-likelihood F-test (n = 2 per group, treated as descriptive) [12]. Candidate TAC-induced peaks were defined identically in both cell types by FDR < 0.05 and log_2FC > 0. A secondary, more permissive endothelial threshold (FDR < 0.1) was evaluated for transparency but excluded from primary reporting because the resulting median r differed from the primary gate by only 0.015 (r_JQ1) and 0.006 (r_WD), well below our pre-planned 0.20 threshold for dual reporting. Candidate peaks with a TAC-arm pseudobulk mean below 1 log-CPM were classified as low-depth (affecting 3 of 607 endothelial candidates); per pre-planned criteria, these were excluded from primary distribution summaries and plotted with distinct symbols.

### Gene activity scores and transcriptional analysis

Gene activity scores were calculated from scATAC-seq data as log1p-normalized fragment counts overlapping gene bodies plus 2 kb upstream promoters. These scores were used exclusively for cell gating and functional module readouts (proliferation module [PROLIF]: *Mki67, Ccnb1, Cdk1, Top2a, Aurkb*; angiogenesis module [ANGIO]: *Kdr, Flt1, Esm1, Apln, Egr1, Cxcr4*), and were never used as inputs for retention ratio estimation.

Paired scRNA-seq data from the same suspensions [1] were processed using Seurat (v5) and Signac [16, 17]. Endothelial cells were identified by canonical marker expression (631–1,119 cells per condition), and candidate ATAC peaks were linked to the nearest TSS within 50 kb. Set-level transcriptional reversal was computed on condition-level RNA pseudobulk profiles; directional concordance between ATAC and RNA reversal equalled the permutation null expectation and was therefore recorded as uninformative. Transcriptional trajectories for *Nrg1* (4.03 → 5.40 → 3.61 → 4.39 log-CPM across Sham, TAC, TAC+JQ1, and withdrawal) and the broad-gate endothelial sensitivity metrics (comparing median difference, dip test statistic, and distribution overlap) are provided in the Supplement.

### Reversal ratio and denominator filtering

For each peak, the retention/reversal ratio was defined as:

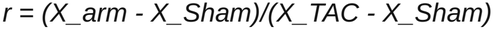

where X denotes the condition mean on the log1p(CPM × 10^6) scale, and arm corresponds to either TAC+JQ1 or JQ1 withdrawn. To avoid small-denominator instability, peaks with |Δ_TAC| = |X_TAC - X_Sham| < 0.1 or X_TAC < log1p(1) were excluded from ratio calculations. Identical formulas and filter constants were applied across cell types without cell-type-specific parameter tuning. By definition, all TAC-induced candidate peaks exceeded the |Δ_TAC| ≥ 0.1 threshold (zero candidates excluded); the filter’s functional role is to screen out near-zero denominators among matched stable control peaks during ratio evaluation.

### Matched-background null model and permutation testing

Control peak pools were restricted to non-induced regions (|log_2FC| < 0.25 and FDR > 0.5). Each candidate peak was matched 3:1 to control peaks via stratified greedy nearest-neighbour matching on z-score-standardized GC content, peak width, and log_10(TSS distance + 1), following a MatchIt-style implementation [15]. A matched stratum was deemed evaluable only if the candidate peak and at least two of its matched controls passed the |Δ_TAC| ≥ 0.1 denominator filter; this structural attrition is reported as an explicit component of the results (Fig. 2A), and post-matching covariate balance (standardized mean differences) is detailed in the Supplement. Within evaluable strata, we performed B = 1,000 within-stratum label permutations using a fixed random seed (set.seed(1)). Both one-sided empirical p-values (testing observed ≥ null, computed as (1 + Σ I(null ≥ observed)) / (B + 1)) and two-sided empirical p-values (based on absolute deviations from the null mean) are reported. Two set-level estimators were computed in parallel: the per-peak median of r and the aggregate ratio (Σ Δ_arm / Σ Δ_TAC), with the pre-planned rule that the aggregate estimator governs interpretation if the two diverge. Equivalence testing was conducted using the two one-sided tests (TOST) procedure with equivalence bounds of δ = ± 0.1 and 90% confidence intervals generated via 1,000 bootstrap resamples across strata [13]. Equivalence was declared only if the entire 90% CI fell within ± 0.1 of the null mean.

### Reliability diagnostic and artifact evaluation

To assess whether individual per-peak ratios are interpretable, we compared the between-replicate error variance of Δ_TAC (σ^2_noise, estimated across the two animals per condition) against the across-peak variance among stable peaks (σ^2_observed). The reliability ratio was calculated as λ = 1 - σ^2_noise / σ^2_observed. A negative value (λ < 0) indicates that measurement noise exceeds true biological variance across loci, disqualifying individual per-peak point estimates from main-text reporting and precluding classical errors-in-variables attenuation correction (for which the aggregate estimator served as our pre-planned robust fallback). To test for denominator-driven artifacts, we evaluated: (i) per-peak r across deciles of |Δ_TAC| within stable peaks; (ii) absolute accessibility shifts (|Δ_JQ1|) between induced and stable sets; and (iii) Spearman correlation (ρ) between Δ_TAC and Δ_JQ1 within stable peaks. Unimodality of r distributions was evaluated using Hartigan’s dip test with 1,000 Monte Carlo permutations [14]. To address denominator-depth confounding in cross-cell-type comparisons of r_WD, we performed within-cell-type linear regression of r_WD on Δ_TAC, reporting nearest-neighbour denominator matching as the primary cross-cell-type contrast and analysis of covariance (ANCOVA) as a sensitivity analysis.

## 5. Declarations

### Data and code availability

Source sequencing data are publicly available through the NCBI Gene Expression Omnibus under accession number GSE155882 [9]. All analysis scripts, including the pre-planned analysis decisions and decision rules, random seeds, and package versions, are archived at Zenodo (doi:10.5281/zenodo.25075570); the complete reproducible computational notebook and the derived results tables are provided in the Supplementary Information.

## Supporting information

Supplementary material:S1-S9.tables at DOI 10.5281/zenodo.25075570

## Acknowledgements

We thank M. Alexanian, T. A. McKinsey, and colleagues for generating the single-cell ATAC-seq and RNA-seq data and for making them publicly available through the Gene Expression Omnibus (GSE155882) [1].

## Author contributions

C.Z. conceived and designed the study, curated the data, performed the computational and statistical analyses, and wrote the original draft of the manuscript. P.Z. conceived and supervised the study, administered the project, and critically reviewed and revised the manuscript. Both authors read and approved the final manuscript.

## Competing interests

The authors declare no competing interests.

## Notes

https://doi.org/10.5281/zenodo.25075570

### Competing Interest Statement

The authors have declared no competing interest.

