## Supplementary material:S1-S9.tables at DOI 10.5281/zenodo.25075570 for "Retention of pressure-induced chromatin accessibility does not exceed a matched-background null": supplementary_materials.pdf

### S1. Artifact checks for the induction-strength gradient (M4)

Three pre-planned checks, any one positive sufficient to call the gradient an estimator artifact. None was positive: (1) r versus |d_TAC| deciles within stable peaks shows no decreasing shape (figure below); (2) absolute JQ1-arm changes differ between induced and stable sets (median 0.626 vs 0.197), with genuine co-movement inside the stable set (rho = 0.47); (3) errors-in-variables correction was not computable (negative reliability ratio, documented), and the pre-planned aggregate estimator confirmed direction and magnitude (induced 0.543/0.552 vs stable 0.902/0.941).

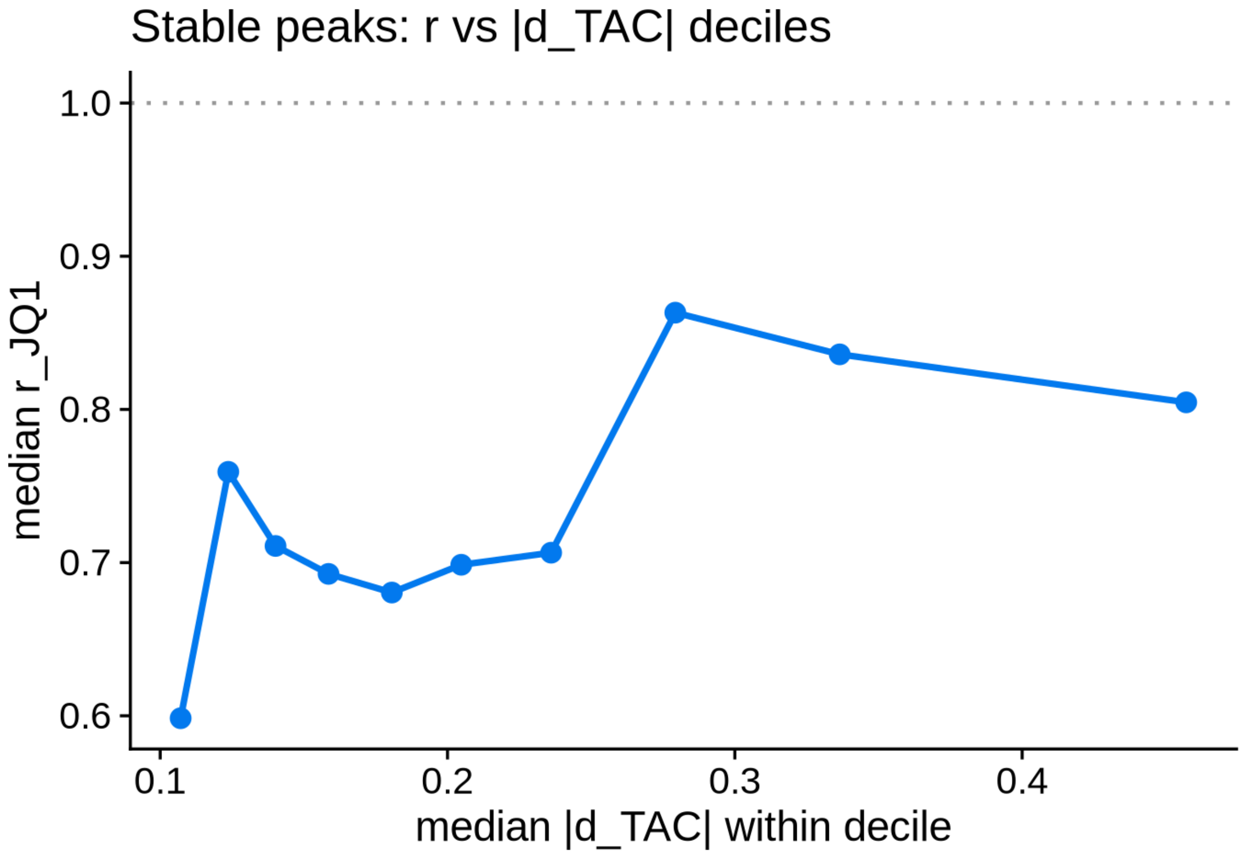


S1 Fig. r_JQ1 versus |d_TAC| deciles within stable peaks (shape display only).

### S2. EC module readouts and NRG1 ligand-side transcript

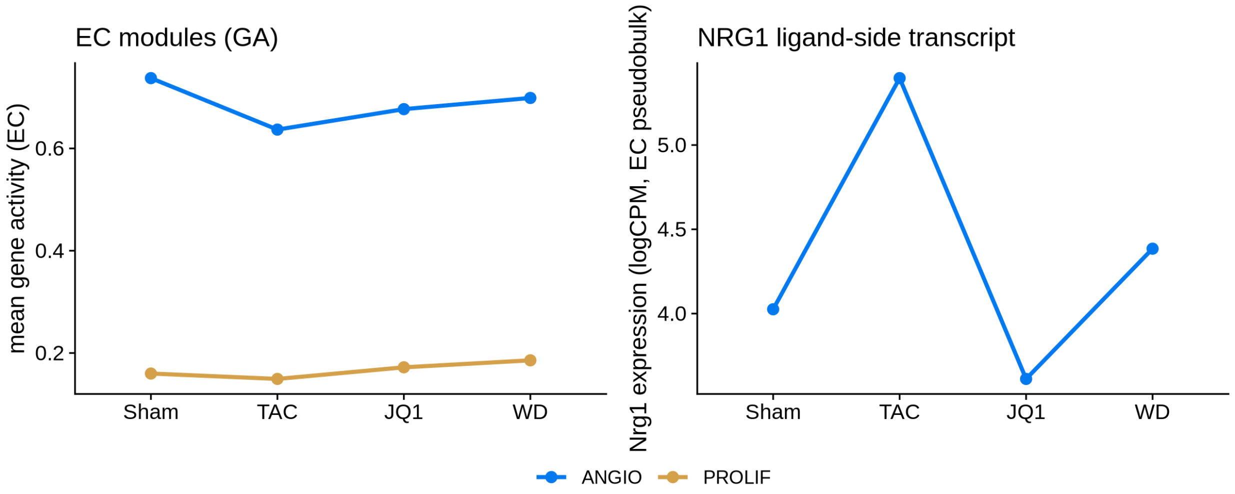


S2 Fig. (Left) PROLIF and ANGIO gene-activity module readouts across the four conditions (gene activity is used for module readouts only and never enters ratio estimation). (Right) NRG1 ligand-side transcript (EC pseudobulk, log-CPM): 4.03 (Sham) to 5.40 (TAC) to 3.61 (JQ1) to 4.39 (withdrawn) - ligand-side transcript level rises with load, is suppressible by BRD4 inhibition, and partially recovers after withdrawal. The NRG1 accessibility track is at background level and is not interpretable; no accessibility conclusion is drawn.

### S3. Broad-gate sensitivity (pre-planned, one-time)

Pre-planned content: comparison of the r_JQ1 distribution of the same 607 endothelial candidate peaks under the strict gate (7,834 nuclei) and the broad gate (26,312 nuclei), by median difference, dip shape, and overlap coefficient only. No differential-accessibility rerun, no candidate recomputation, no downstream modules.

| gate | n_peaks | median_r_JQ1 | dip_D | dip_p | overlap_vs_strict |
| --- | --- | --- | --- | --- | --- |
| strict | 604 | 0.547 | 0.0107 | 0.948 | 1.000 |
| broad | 595 | 0.434 | 0.0110 | 0.944 | 0.752 |

Both gates give unimodal distributions with high overlap (0.75); the broad-gate median (0.434) is lower than the strict-gate median (0.547), directionally consistent with the within-type depth slope (lower coverage inflates the ratio). Gate choice was made before any retention analysis; no selection between gates was made on retention results.

### S4. APRE set: exploratory withdrawal-arm-specific recheck

The fibroblast APRE set (707 peaks; 156 evaluable strata), defined by a retention-adjacent criterion in earlier analysis stages, is reported as an exploratory recheck. It likewise does not exceed the matched-background null.

| set | arm | estimator | observed | p1 | p2 | eff | null_mean | null_sd | n_eval |
|---|---|---|---|---|---|---|---|---|---|
| fib_APRE | r_JQ1 | per_peak_median | 0.571 | 0.975 | 0.102 | -0.083 | 0.654 | 0.054 | 156 |
| fib_APRE | r_WD | per_peak_median | 0.756 | 0.955 | 0.079 | -0.084 | 0.840 | 0.045 | 156 |
| fib_APRE | r_JQ1 | aggregate | 0.616 | 0.999 | 0.007 | -0.127 | 0.743 | 0.045 | 156 |
| fib_APRE | r_WD | aggregate | 0.767 | 1.000 | 0.004 | -0.113 | 0.881 | 0.039 | 156 |

### S5. Post-match covariate balance (standardised mean differences)

SMDs between candidates and the stable pool before matching, and between candidates and their 3:1 matched controls after matching. Post-match SMDs are near zero on all three matching variables.

| set | n_strata | gc_before | gc_after | pkwidth_before | pkwidth_after | tss_dist_before | tss_dist_after |
|---|---|---|---|---|---|---|---|
| EC | 207 | -0.168 | -0.000 | 0.552 | 0.008 | 0.457 | -0.000 |
| fibroblast (opened) | 1769 | -0.315 | -0.098 | 0.199 | 0.074 | 0.542 | 0.176 |
| fibroblast (APRE) | 156 | -0.439 | 0.001 | 0.292 | 0.004 | 0.566 | 0.004 |

### S6. Equivalence testing (TOST, delta = 0.1)

Effect = observed - null mean; 90% CI from 1,000 bootstrap resamples over stratum candidates. Equivalence is declared only when the entire 90% CI lies within +/-0.1. One of eight contrasts (endothelial withdrawal arm, per-peak median) meets the criterion; the summary wording therefore remains "not detected".

| set | arm | estimator | obs | null_mean | effect | ci5.5. | ci95.95. | equivalent |
|---|---|---|---|---|---|---|---|---|
| EC | JQ1 | median | 0.577 | 0.648 | -0.071 | -0.131 | -0.029 | 0 |
| EC | JQ1 | aggregate | 0.556 | 0.686 | -0.130 | -0.160 | -0.100 | 0 |
| EC | WD | median | 0.552 | 0.615 | -0.063 | -0.094 | -0.037 | 1 |
| EC | WD | aggregate | 0.566 | 0.675 | -0.109 | -0.135 | -0.084 | 0 |
| fib_opened | JQ1 | median | 0.356 | 0.552 | -0.195 | -0.209 | -0.183 | 0 |
| fib_opened | JQ1 | aggregate | 0.363 | 0.525 | -0.162 | -0.174 | -0.151 | 0 |
| fib_opened | WD | median | 0.642 | 0.745 | -0.103 | -0.111 | -0.093 | 0 |
| fib_opened | WD | aggregate | 0.641 | 0.755 | -0.114 | -0.123 | -0.106 | 0 |

### S7. Per-peak distribution shape (no point estimates)

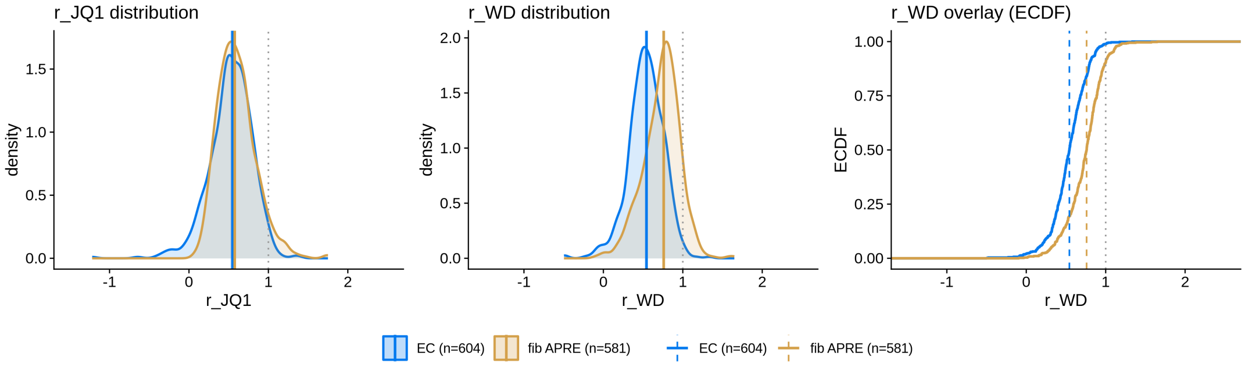


S7 Fig. Per-peak r distributions, shown as distribution shape only (density overlays and ECDF with set-level medians marked); per-peak point estimates are not interpretable (negative reliability ratio, main text section 2.4) and are not reported.

### S8. Paired transcription layer

scRNA-seq from the same suspension (same hearts, same four conditions, paired replicates; GEO design of GSE155882). Endothelial cells per condition: 631-1,119. Of 431 genes linked to the 607 endothelial candidates (nearest TSS within 50 kb), 110 were detected and 76 evaluable; set-median RNA-side reversal 0.107 (95% CI -0.152 to 0.402) in the JQ1 arm and 0.412 (0.301-0.544) in the withdrawal arm, versus set-median ATAC-side 0.482 on the same genes. The direction-concordance statistic was uninformative (observed 0.763 equals the permutation null mean, $p = 1.0$). This is a suggestive accessibility-transcription gap at the set level, not decoupling.

### S9. Evaluable-subset characterisation

The 207 evaluable-stratum endothelial candidates versus the 397 excluded: median r_JQ1 0.577 vs 0.531 (KS $p = 0.036$); excluded peaks are narrower (737 vs 868 bp, $p = 8e-5$); no significant shift in GC content or TSS distance. Null-model conclusions are stated for the matchable strata.
